# miR-16–Enriched Extracellular Vesicles Derived from Induced Pluripotent Stem Cells Reduce LPS-Induced Lung Inflammation in Mice

**DOI:** 10.64898/2026.12.27.776970

**Authors:** Harshita Tak, Dharmendra Kumar Soni, Diogo Fróis Vieira, Riki Egoshi, Venkateshwara Rao Dronamraju, Sanchita Ghosh, Diego Quiroga, Roopa Biswas, Samarjit Das

**Author notes:** Authors contributed equally to this work (Harshita Tak, Dharmendra Kumar Soni).

## Abstract

Acute lung inflammation underlies acute lung injury (ALI) and acute respiratory distress syndrome (ARDS), for which no effective pharmacological therapy exists. We tested whether human induced pluripotent stem cell-derived extracellular vesicles (hiPSC-EVs), which carry miR-16-5p, attenuate lipopolysaccharide (LPS)-induced lung inflammation. hiPSC-EVs were 43–58 nm in diameter, tetraspanin-expressed particles (CD63, CD81, CD9), and miR-16-5p was among the most abundant cargo miRs (100,471 reads per million). *In vitro*, LPS-stimulated bronchial epithelial cells (dBCi), hiPSC-EVs suppressed IL-6, IL-1β and IL-8 and raised intracellular miR-16-5p ∼620-fold, consistent with miR transfer from hiPSC-EVs into dBCi. In macrophages (RAW264.7), hiPSC-EVs significantly reduced IL-1β, IL-6, IL-8 and MIP-2 levels. *In vivo*, after retro-orbital delivery in C57BL/6J mice, engineered hiPSC-EVs by near-infrared-labelling, showed progressive cardiopulmonary signal, peaking on day 7 (86.9 ± 12.3%, n = 5) and persisting to day 11. In LPS-induced ALI, hiPSC-EVs pre-treatment significantly reduced bronchoalveolar lavage IL-17A, MCP-1, IL-1β, IL-6 and KC (CXCL1) levels by 79–95%. Histology showed qualitatively improved lung histopathology and a non-significant trend toward lower inflammatory cell density. These findings support hiPSC-EVs as a cell-free approach to limit pulmonary cytokine and chemokine responses, most clearly the neutrophil chemokine KC, the murine counterpart of IL-8.

**Graphical abstract:** 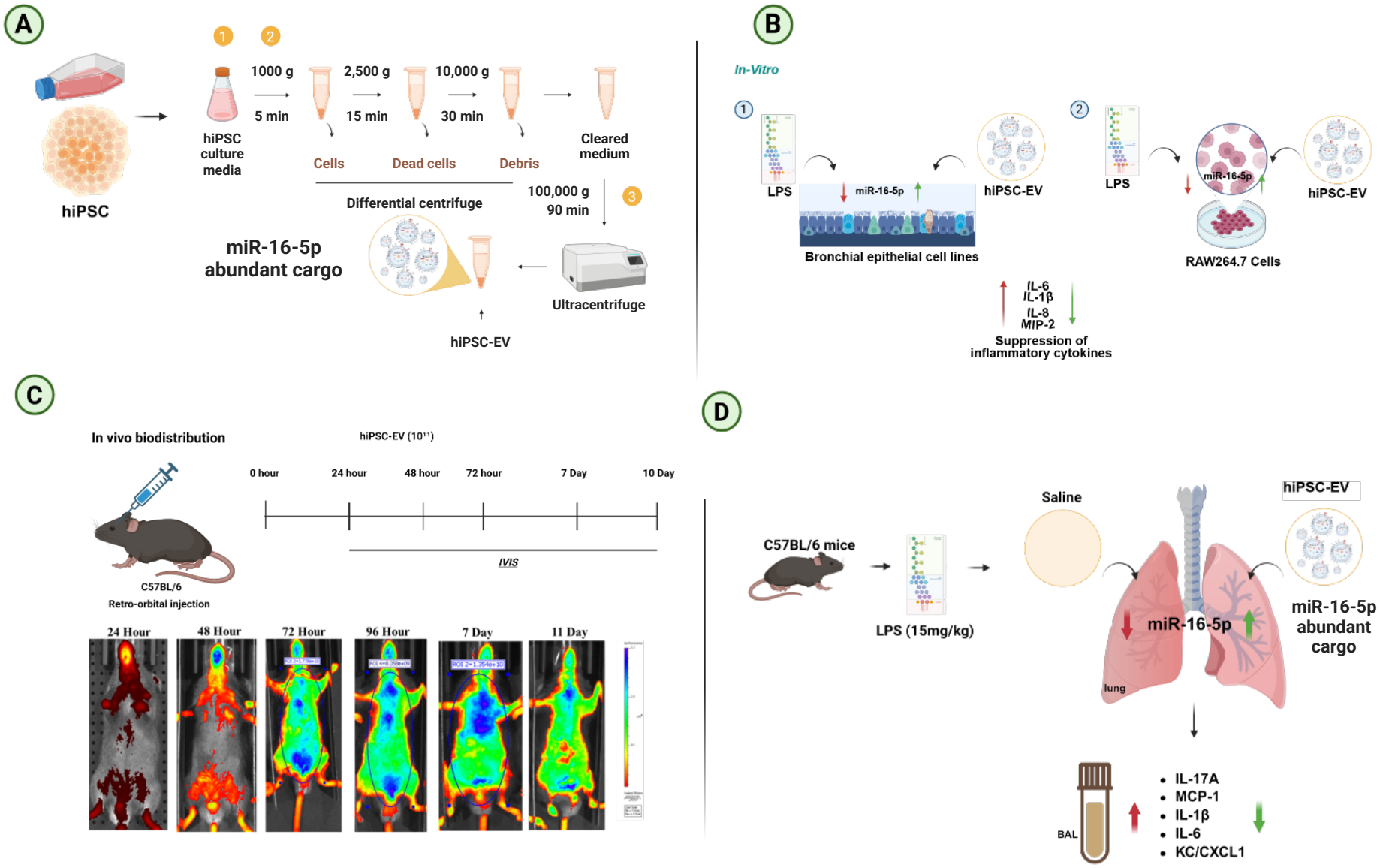

**Graphical abstract.** miR-16-enriched cargo of hiPSC-EVs attenuate LPS-induced lung inflammation. hiPSC-EVs carry high level of miR-16-5p, raise miR-16-5p in lung epithelial cells, macrophages and lung tissues, and reduce LPS-induced inflammatory gene expression and bronchoalveolar lavage cytokines and chemokines. LPS, lipopolysaccharide.

**Key findings:**

1. hiPSC-derived extracellular vesicles contain high level of miR-16-5p and suppress LPS-induced pro-inflammatory gene expression in human bronchial epithelial cells and murine macrophages.
2. *In vivo*, hiPSC extracellular vesicles pre-treatment increases miR-16-5p expression in the lung and mitigate bronchoalveolar lavage cytokines, chemokines and hematopoietic growth factors, including IL-6, IL-17A, KC/CXCL1 and MCP-1.
3. These findings support further evaluation of hiPSC-derived extracellular vesicles as a cell-free preventive approach to acute lung inflammation through miR-16-5p pathway.

## Introduction

Pulmonary inflammation is a pathophysiology of a common to a broad spectrum of respiratory conditions, ranging from acute lung injury (ALI) and acute respiratory distress syndrome (ARDS)^1^ to severe viral pneumonitis^2^, asthma^3^, and idiopathic pulmonary fibrosis (IPF)^4 5^. Dysregulated innate immune activation, excessive production of pro-inflammatory cytokines and chemokines, disruption of the alveolar–capillary barrier, and progressive inflammatory cell infiltration into the lung parenchyma define the aligned pathophysiology of these conditions despite their diverse etiology^6 7^. The most severe forms of this process, ALI and ARDS, have high mortality rates and no FDA approved medication that directly targets the underlying inflammatory cascade^6^. The constant need for innovative treatment approaches that mitigate pulmonary inflammation at its molecular level is highlighted by the translational gap between preclinical discoveries and successful clinical treatments. In pulmonary innate immune cells, NF-κB acts as a central regulator of inflammatory signalling, which promotes expression of cytokines and chemokines such as IL-6, IL-1β, TNF-α, IL-8/CXCL8 and MCP-1/CCL2^8 9,10, 11^. Toll-like receptor 4 (TLR4) signalling in response to microbial ligands such as lipopolysaccharide (LPS), a commonly used experimental stimulus for endotoxin-driven lung inflammation, is the primary mechanism by which this pathway is activated^8,10^

A single mediator blockade often shows limited efficacy in inflammatory lung disease because NF-κB and related cytokine / chemokine networks are highly interconnected and redundant; therefore, upstream or broader multi-target strategies may be beneficial^11–15^. In this context, microRNA (miRNA) based interventions offer a concrete strategy, since miRNAs can act as multi-gene regulators of the inflammatory networks that limit the effectiveness of single-mediator approaches^16–19^. Notably, specific miRNAs are dysregulated in pulmonary inflammatory condition, and miRNA-mediated signalling can modulate inflammatory gene(s) expression in recipient cells, underscoring their role as intercellular regulators of airway inflammation^17,20–22^. miR-16-5p appears to be broadly relevant anti-inflammatory miRNA in pulmonary disease, with reduced expression reported during COVID-19 pandemic, idiopathic pulmonary fibrosis, and experimental asthma^23,24^. Anti-fibrotic and anti-inflammatory miRNAs such as miR-26a in IPF^25^, miR-192-5p^26^, and miR-26a-5p^27^ have been reported to be downregulated across pulmonary inflammation. Circulating miR-16-5p has further been proposed as a prognostic biomarker in community-acquired pneumonia^28^, underscoring its clinical relevance. miR-16-5p overexpression in human bronchial epithelial cell lines reduced TNF-α, IL-1β and IL-6 expression through direct TLR4 targeting^29^. In a rat model of asthma, miR-16-5p downregulation was associated with airway inflammation and fibrosis^30^. In pulmonary fibrosis models, bronchial epithelial cell-derived EVs suppressed TGF-β driven profibrotic signalling through miRNA-dependent mechanisms^31^ and exosomal miR-16-5p specifically attenuated bleomycin induced lung fibrosis by inhibiting the mTORC2-SPARC axis *in-vivo* ^32^. EVs are well positioned to mediate intercellular miRNA transfer, protecting cargo from degradation and immune recognition ^33^. Therefore, in this study, we characterized hiPSC-derived EVs using MISEV2023 guidelines, evaluated their anti-inflammatory activity in LPS stimulated airway epithelial and macrophage cell models and in a murine model, and determined their biodistribution kinetics following systemic delivery in C57BL/6J mice.

## Methods

The following materials and methods were utilized in this present study to validate the anti-inflammatory mechanism of LPS-induced pulmonary inflammation in lungs using *in-vitro* and *in-vivo* models.

### Animals

All animal procedures were conducted in accordance with protocols approved by the Institutional Animal Care and Use Committee of the Johns Hopkins University. Male C57BL/6J mice (8-10 weeks of age) from Jackson Laboratory were used for hiPSC-EVs treatment. Mice were maintained on a standard laboratory chow diet with ad libitum access to food and water. Mice were randomly assigned to either Control, LPS and LPS+EVs treatment groups (n = 3–5 per group).

A pre-treatment of hiPSC-EVs at a concentration of 10¹¹ particles or PBS was retro-orbitally injected into the LPS+EVs or control group. Mice were challenged with LPS from Escherichia coli O111:B4 (L2630-25MG) at dose of 15 mg/kg body weight or PBS after 9 hour of hiPSC-EVs / PBS administration for 18 hours.

### Biodistribution of hiPSC-EVs

hiPSC-EVs (10¹¹ particles) were labelled using ExoGlow-Vivo EV Labelling Kit (Near IR) (System Biosciences, cat. EXOGV900A-1) as per the manufacturer’s protocol^34^. Mice (n = 5) were administered labeled-EVs via retro-orbital injection. In vivo near-infrared fluorescence imaging was performed using the IVIS imaging system (Xenogen) equipped with an Andor iKon CCD camera (IS1651N7095), operated with Living Image software version 4.5.2. Mice were imaged under isoflurane anaesthesia at 24 hours, 48 hours, 72 hours, 96 hours, 7 days, and 11 days following retro-orbital injection of hiPSC-EVs labelled with the ExoGlow. All images were acquired in epi-illumination mode using an excitation filter of 745 nm and an emission filter of 820 nm, with an exposure time of 1 second, f/stop of f/2, medium binning factor of 8 (M8), and a field of view of 13.2 cm. Fluorescence signal was quantified as average radiant efficiency [p/s/cm²/sr / µW/cm²] within manually defined whole-body regions of interest (ROIs) using Living Image 4.5.2. Images are displayed as pseudocolor epi-fluorescence overlays on the corresponding photographic image.

### Histopathology

Mouse lung sections were fixed in formalin and embedded in paraffin as per the protocol previously described ^35^. Masson-Trichrome, and H&E staining were performed on lung tissue section of control, LPS and LPS+EVs group. Slides were scanned using Motic Easyscan Pro at 40x objective magnification and exported in SVS format at a spatial resolution of 0.2577µm per pixel. All slides were processed using identical image analysis parameter to ensure consistent quantitative assessment across experimental groups.

### Region of interest annotation and curation

Region of lung parenchyma selected for quantitative analysis were manually delineated as polygonal regions of interest (ROIs) in QuPath (version0.5.0). as each experimental group was co-embedded on a single histological slide, each ROI corresponds to tissue section of one individual animal. Adjacent annotations representing the same anatomical region were merged before analysis. Annotations that did not pass quality control were excluded from analysis. ROI boundaries and associated metadata were exported and converted into binary masks for subsequent image and cellular analyses.

### AI based nuclear segmentation and immune cell classification

Cellular composition within each curated ROI was quantified using a two-tier computational pathology workflow. Nuclei were segmented from H&E whole-slide images using CellViT^++^ with a SAM-H segmentation backbone, followed by broad cell-type classification using the PanNuke-trained CellViT^++^ classifier, which assigns nuclei to inflammatory, epithelial, connective tissue, neoplastic, and dead-cell categories^36,37^. Segmented nuclei were represented as polygonal objects and assigned to ROIs according to the location of their geometric centroid. Nuclei located outside the curated ROIs were excluded from subsequent analyses. For each ROI, absolute cell counts, relative cell-type proportions, and area-normalized cell densities (cells/mm²) were computed.

To resolve the inflammatory compartment into specific immune-cell populations, the same nuclear segmentations were independently classified using ImmunOcto^36,37^, which identifies neutrophils, lymphocytes, plasma cells, eosinophils, epithelial cells, and connective tissue cells. Neutrophils, lymphocytes, plasma cells, and eosinophils were additionally combined into a broad inflammatory-cell category for comparison with the CellViT^++^ inflammatory class. For each predicted cell population, absolute counts, relative proportions, and area-normalized cell densities were calculated at the ROI level. Area normalization used the refined sample area, which excludes external background pixels, to correct for variation in annotated ROI size.

### Alveolar airspace morphometry

Alveolar airspace morphometry was assessed from the same curated ROIs using a topology-based segmentation approach applied in QuPath. The proportion of alveolar airspace within each ROI (alveolar airspace percentage) and the 90th-percentile airspace area (P90 airspace area, µm²) were calculated per ROI as measures of overall airspace fraction and individual airspace size, respectively. The P90 metric was used in preference to the mean because it is less sensitive to segmentation artifacts at airspace boundaries.

### Undifferentiated hiPSC Culture

Human induced pluripotent stem cells (hiPSCs) were cultured in Essential 8 medium on vitronectin-coated dishes, with daily media changes and passaging at 80–90% confluence using TrypLE Express Enzyme supplemented with Y-27632 ^38^.

### Extracellular Vesicles (EVs) isolation

EVs were isolated from hiPSC-conditioned culture media by differential centrifugation^39^. Conditioned medium was centrifuged at 1,000 × g for 5 minutes at 4°C, and 1.9 mL of the supernatant was collected. The collected supernatant was further centrifuged at 2,500 × g for 15 minutes at 4°C, yielding 1.85 mL of clarified supernatant. A third centrifugation at 10,000 × g for 30 minutes at 4°C was performed, and 1.85 mL of supernatant was collected. From this, 1.5 mL was transferred to Beckman ultracentrifuge tubes and subjected to ultracentrifugation at 100,000 × g (43,000 rpm) for 90 minutes at 4°C (Beckman Model Tl-100 Ultra Centrifuge). The supernatant was carefully aspirated, and the remaining 200 µL pellet constituted the isolated exosome fraction, which was stored at −20°C until further use.

### Extracellular Vesicles (EVs) Characterization

There are two different methods were used to quantify and size determination.

**1. FluoroCet exosome quantification:** Total EV concentration in isolated hiPSC-EVs fraction was determined using the FluoroCet Exosome Quantitation Kit (System Biosciences, cat. FCET96A-1) according to the manufacturer’s protocol^40^. Fluorescence intensity was measured using CLARIOstar *Plus, BMG LABTECH* at excitation/emission wavelengths of 485/535 nm.
**2. Extracellular Vesicles (EVs) Phenotyping by Leprechaun SP-IRIS Platform:** The Leprechaun Exosome Human Tetraspanin Kit (cat. #251-1044, Unchained Labs, UK) was used to characterize the exosomes fraction isolated from hiPSC-conditioned culture media, as per the manufacturer’s instructions^41^. Briefly, approximately 1 × 10⁵ particles suspended in 50 µL of the supplied incubation buffer were applied to background-scanned Leprechaun Loonis and incubated at room temperature for overnight. Following incubation, loonis were washed three times with the wash buffer. Captured exosomes were subsequently co-stained with a cocktail of fluorescently conjugated anti-tetraspanin detection antibodies (anti-CD63, anti-CD81, and anti-CD9), incubated for 1 hour at room temperature, and washed prior to imaging. Loonis were scanned using the Leprechaun instrument, capturing both interferometric microscopy (IM) and fluorescence signals corresponding to the canonical exosomal tetraspanin markers CD63, CD81, and CD9. The images obtained were processed using Leprechaun Analysis software (version 2.0.2) to measure particle concentration (particles/mL) per tetraspanin capture site and particle size distribution (nm).

### Cell Culture

BCi-NS1.1 basal bronchial epithelial cells were cultured, maintained, and differentiated on Trans-well or Snap-well inserts under air–liquid interface conditions^42^. Human BCi-NS1.1 basal stem cells (kindly provided by Dr. Ronald Crystal, Weill Cornell Medical College) were seeded at a density of 5 × 10⁵ cells/cm² on 12-mm Snap-well or Trans-well inserts and 9 × 10⁵ cells/cm² on 24-mm Trans-well inserts. All experiments were performed in differentiated BCi-NS1.1 (dBCi) after maintaining at the air–liquid interface for 25-28 days. RAW 264.7 γNO(–), a murine macrophage cell line, was purchased from ATCC (cat. no. CRL-2278), and were cultured and subdivided according to the manufacture’s instruction. 2.5 × 10⁵ RAW264.7 cells were plated in a 6-well plate. All cells were maintained in a humidified tissue culture incubator at 37°C, 5% CO₂.

### LPS Stimulation and hiPSC-EVs Treatment

For inflammatory stimulation, both cell lines (dBCi and RAW264.7) were stimulated with lipopolysaccharide (LPS; Sigma-Aldrich) at a concentration of 10 µg/mL to establish a reproducible inflammatory baseline. Concurrent with LPS stimulation, cells were treated with hiPSC-EVs for 6 hours at two concentrations: a lower dose of 2.1 × 10⁸ particles/mL (+) and a higher dose of 4.2 × 10⁸ particles/mL (++) in dBCi cells, and for 24 hours at the lower dose only (2.1 × 10⁸ particles/mL) in RAW264.7 macrophages. LPS-stimulated, EV-untreated cells served as the reference control (set to 1.0) for all relative gene expression analyses. Exosome concentrations were determined by FluoroCet fluorometric quantification (System Biosciences, cat. FCET96A-1) as described above.

### RNA isolation and RT-PCR

Following treatment, total RNA enriched for small RNAs was extracted using the mirVana miRNA Isolation Kit (Thermo Fisher Scientific, Frederick, MD, USA) following the manufacturer’s protocol. For lung tissue, total RNA was isolated using the miRNeasy Mini Kit (Qiagen) according to the manufacturer’s protocol. RNA yield and quality were analyzed on a NanoDrop spectrophotometer ND-1000 (Thermo Fisher Scientific Inc., Rockville, MD, USA) with all samples showing Ab_260_/Ab_280_ absorbance ratios between 1.8 and 2.0, indicative of high-quality RNA. cDNA synthesis and gene expression were performed using High-Capacity cDNA Reverse Transcription Kit (Applied Biosystems, Cat # 4368813) and TaqMan gene expression assay, respectively, accordingly the manufacturer’s instructions. The 2^−ΔΔCT^ method was applied for the calculation of relative fold changes, where normalization of real-time PCR data for genes and miRs was attained against β-actin for mRNAs, U6 snRNA for miRNAs in cultured cells and SNORD68 for miRNAs in lung tissue (endogenous controls); in vitro values are expressed relative to LPS-stimulated controls.

### Small RNA sequencing

Total RNA, including small RNA species, was extracted from hiPSC-EVs fraction using the Serum/Plasma Advanced RNA Isolation Kit (Cat no. / ID. 217204, Qiagen) according to the manufacturer’s protocol. RNA quantity and integrity were assessed using the Nanodrop (Thermo Fisher Scientific) prior to library preparation. Small RNA libraries were constructed using the QIAseq miRNA Library Kit (Qiagen, cat. # 331505) following the manufacturer’s instructions. This employs ligation-based adapter chemistry to capture small RNA species in the 18–40 nucleotide range, followed by reverse transcription and PCR amplification with unique index primers to enable multiplexed sequencing (QIAseq miRNA 96 Index IL Kit (Qiagen, cat. # 331565)). Sequencing was performed on the Illumina NovaSeq platform. Raw sequencing reads were processed in RNA analysis portal (Qiagen) and miRNA expression was quantified as reads per million mapped reads (RPM).

### Cytokine and Chemokines detection and quantification

The levels of cytokine and chemokines in bronchoalveolar lavage (BAL) samples from LPS challenged and hiPSC-EVs-treated mice, only LPS challenged mice, and control only PBS treated mice were assessed by Luminex multiplex assays with the Bio-Plex Pro Mouse Cytokine 23-plex Assay (Bio-Rad, cat. no. M60009RDPD). BAL samples were vortexed for 10s and then centrifuged to pellet and remove debris. Subsequently, the samples were processed according to the Bio-Plex Pro Mouse Cytokine, Chemokine, and Growth Factor Assays instruction manual (Bio-Rad). In brief, 50 μL of 1× coupled magnetic beads was added to each well and washed twice with 100 μL of Bio-Plex Wash Buffer using a Bio-Plex Pro Wash Station (Bio-Rad). Then, 50 μL of the appropriate samples, standards, or blanks (using Bio-Plex Sample Diluent for blanks) was added to each well. Plates were incubated on an orbital shaker at 850 ± 50 rpm at room temperature for 30 min in the dark. After incubation, plates were washed three times with 100 μL of wash buffer using a magnetic plate washer, and 25 μL of 1× detection antibody was added to each well. The plates were incubated for 30 min at room temperature with shaking at 850 rpm. After three washes, 50 μL of 1× streptavidin-PE was added to each well and incubated for 10 min at room temperature with shaking at 850 rpm. Following this, plates were washed three times and the beads were resuspended in 125 μL of assay buffer with shaking at 850 rpm for 30 s. Finally, the plates were analysed using a Bio-Plex 200 System (Bio-Rad) according to the manufacturer’s instructions.

### Statistical analysis

Data are presented as mean ± standard error of the mean (SEM). For *in vivo* experiments, the individual animal was the unit of analysis (“n” values are given in each figure legend). Differences among the three groups (control, LPS and LPS + hiPSC-EVs) were assessed by one-way analysis of variance (ANOVA) followed by Tukey’s multiple-comparisons test in GraphPad Prism (version 10.4.2). A p value < 0.05 was considered statistically significant. Biodistribution time-course data (n = 5 mice) are presented as mean ± SEM without statistical testing.

## Results

### Global profiling and validation of miRNA cargo in hiPSC-EVs

Extracellular vesicles (EVs) were isolated from hiPSC-conditioned media by differential centrifugation including ultracentrifugation, in accordance with MISEV2023 guidelines ^43,44^. FluoroCet quantification revealed consistent hiPSC-EVs yields across three independent culture batches (C1–C3), ranging from ∼2.3 to 2.8 × 10¹⁰ particles/ml (**Figure 1B),** demonstrating less batch variability. Single-particle tetraspanin profiling on the Leprechaun SP-IRIS platform confirmed capture of discrete vesicles across CD63, CD81, and CD9 functionalized chip surfaces^45^ (**Figure 1C).** Across the three culture batches, CD81⁺ EVs were the most abundant subpopulation, reaching ∼4.5 × 10⁹ particles/ml in batch C1, while CD63⁺ and CD9⁺ populations were generally detected at lower concentrations (**Figure 1D).** This inter-batch variability in tetraspanin subpopulation abundance is consistent with reported heterogeneity in EV surface composition across cell sources^46^. Particle diameters across all capture sites ranged from ∼43 to 58 nm (**Figure 1E),** confirming enrichment of exosome fraction^47 48^. As shown in **Table 1**, miR-302a is the most abundant miRNA in the cargo of hiPSC-EV. Interestingly, miR-16-5p is the second highest abundant miRNA (RPM =100471.1) ^49^.

**Figure 1.**
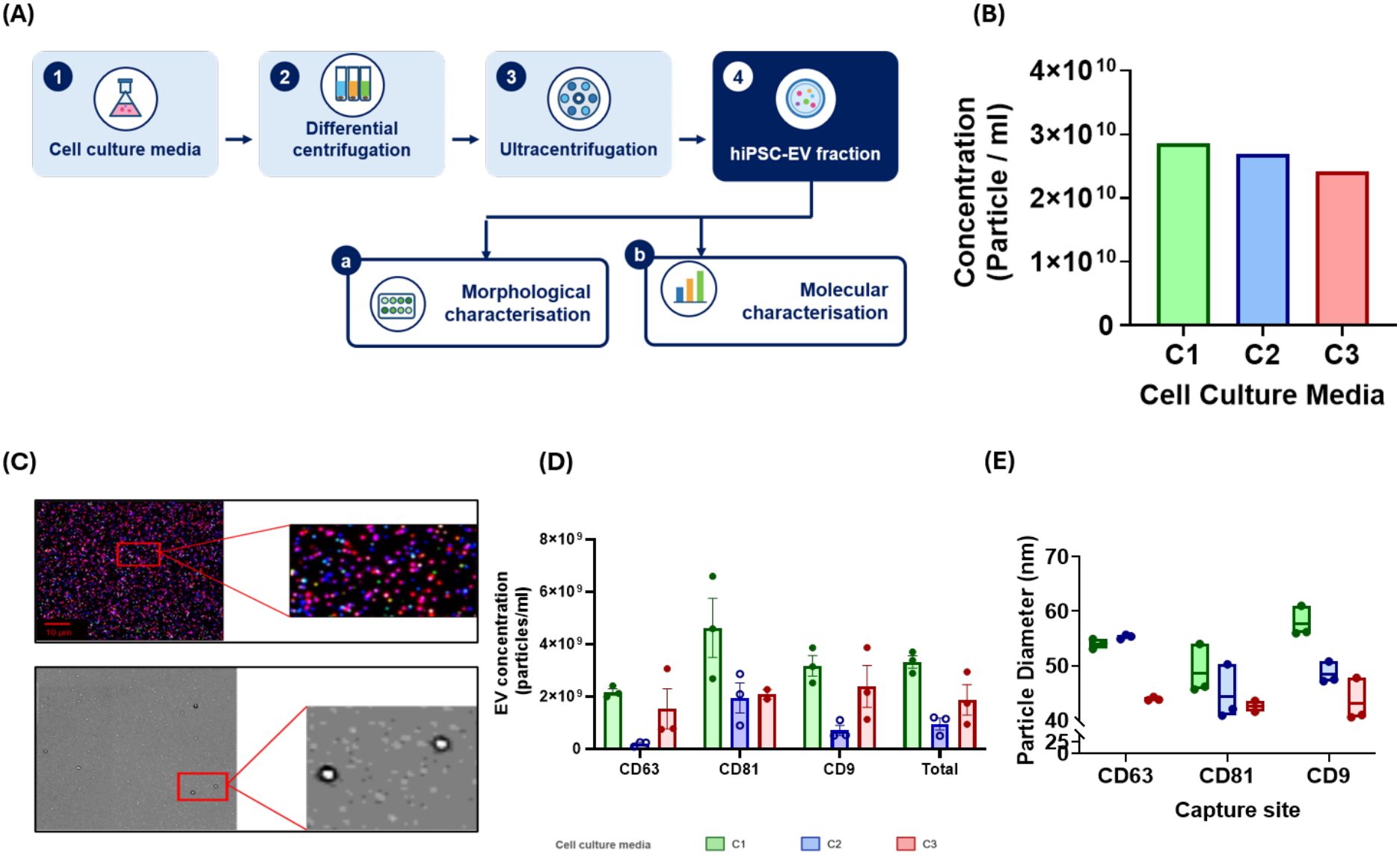
Isolation and characterization of hiPSC-EVs. **(A)** Schematic of EV isolation workflow: hiPSC-conditioned culture media were processed by differential centrifugation and ultracentrifugation to obtain the EV fraction, which was subjected to **(a)** morphological and **(b)** molecular characterization in accordance with MISEV2023 guidelines. **(B)** Particle concentration per ml of conditioned media from three independent culture batches (C1–C3), quantified by FluoroCet. **(C)** Representative single-particle interferometric reflectance imaging (SP-IRIS; Leprechaun) images of captured vesicles; upper, fluorescence image of tetraspanin-labeled particles; lower, label-free interferometric image; insets show magnified views of the boxed regions. **(D)** Concentration (particles/ml) of CD63⁺, CD81⁺ and CD9⁺ exosomes and total captured exosomes from the three culture media batches (C1–C3). (E) Particle diameter (nm) of exosomes on each tetraspanin capture site for the three culture media batches (C1–C3). Colours denote culture media batches C1 (green), C2 (blue) and C3 (red) throughout. In **(D)** and **(E)**, each dot represents one technical replicate, with three replicate images acquired per sample on the Leprechaun SP-IRIS platform (n = 3). Data in **(D)** are mean ± SEM; box plots in **(E)** show the median and range of the three replicates.

**Table 1:** miRNA profile in hiPSC-EVs, ranked by reads per million (RPM)

| **miR** | **RPM** |
|---|---|
| hsa-miR-302a-5p | 157313.3675 |
| **hsa-miR-16-5p** | **100471.1271** |
| hsa-miR-93-5p | 99739.04919 |
| hsa-miR-92a-3p | 66308.34679 |
| hsa-miR-182-5p | 49923.81966 |
| hsa-miR-183-5p | 42326.35996 |
| hsa-miR-302b-3p | 40216.55119 |
| hsa-miR-25-3p | 39410.08832 |
| hsa-miR-148a-3p | 26014.36343 |
| hsa-miR-151a-3p | 21819.29339 |
| hsa-miR-103a-3p/107 | 20382.89227 |
| hsa-miR-191-5p | 16124.13604 |
| hsa-miR-205-5p | 13598.94676 |
| hsa-miR-21-5p | 12903.23515 |
| hsa-miR-302a-3p | 12819.115 |
| hsa-miR-101-3p | 11312.99811 |
| hsa-miR-7-5p | 11058.06309 |
| hsa-miR-30e-5p | 10170.40716 |
| hsa-miR-20b-5p | 8697.400736 |
| hsa-miR-302d-3p | 8145.060954 |

### EV-derived from hiPSC attenuate LPS-induced cytokine expression and upregulate miR-16-5p in bronchial epithelial cells and macrophages

To determine whether hiPSC-EVs could attenuate LPS-induced inflammation, pro-inflammatory gene expression was assessed in bronchial epithelial cells (dBCi cell line) and macrophages (RAW264.7 cell line) by RT-qPCR, with LPS-stimulated, hiPSC-EVs-untreated cells serving as the reference. miR-16-5p, a well-characterized negative regulator of inflammatory cytokine signaling^49^, was markedly upregulated in a dose-dependent fashion, reaching approximately 620-fold above LPS-only levels at the higher hiPSC-EVs dose (*p* < 0.05; **Figure 2A**), indicating active miRNA transfer from hiPSC-EVs to recipient cells. In dBCi cells, hiPSC-EVs treatment significantly reduced IL-6 (**Figure 2B**), IL-1β (**Figure 2C**), and IL-8 (**Figure 2D**) expression relative to LPS controls (*p* < 0.05). The lower dose (2.1 × 10⁸ particles/mL) produced the greatest suppression of IL-1β and IL-8, while partial recovery was observed at the higher dose (4.2 × 10⁸ particles/mL), suggesting a bi-phasic hiPSC-EVs response. In macrophages, treatment with hiPSC-EVs significantly suppressed all four LPS-induced targets, such as IL-1β, IL-6, IL-8, and MIP-2 (*p* < 0.05; **Figure 2E–H**). Together, these data show that hiPSC-derived exosomes reduced LPS-induced pro-inflammatory gene expression in two cell models, with a biphasic dose response in dBCi cells.

**Figure 2.**
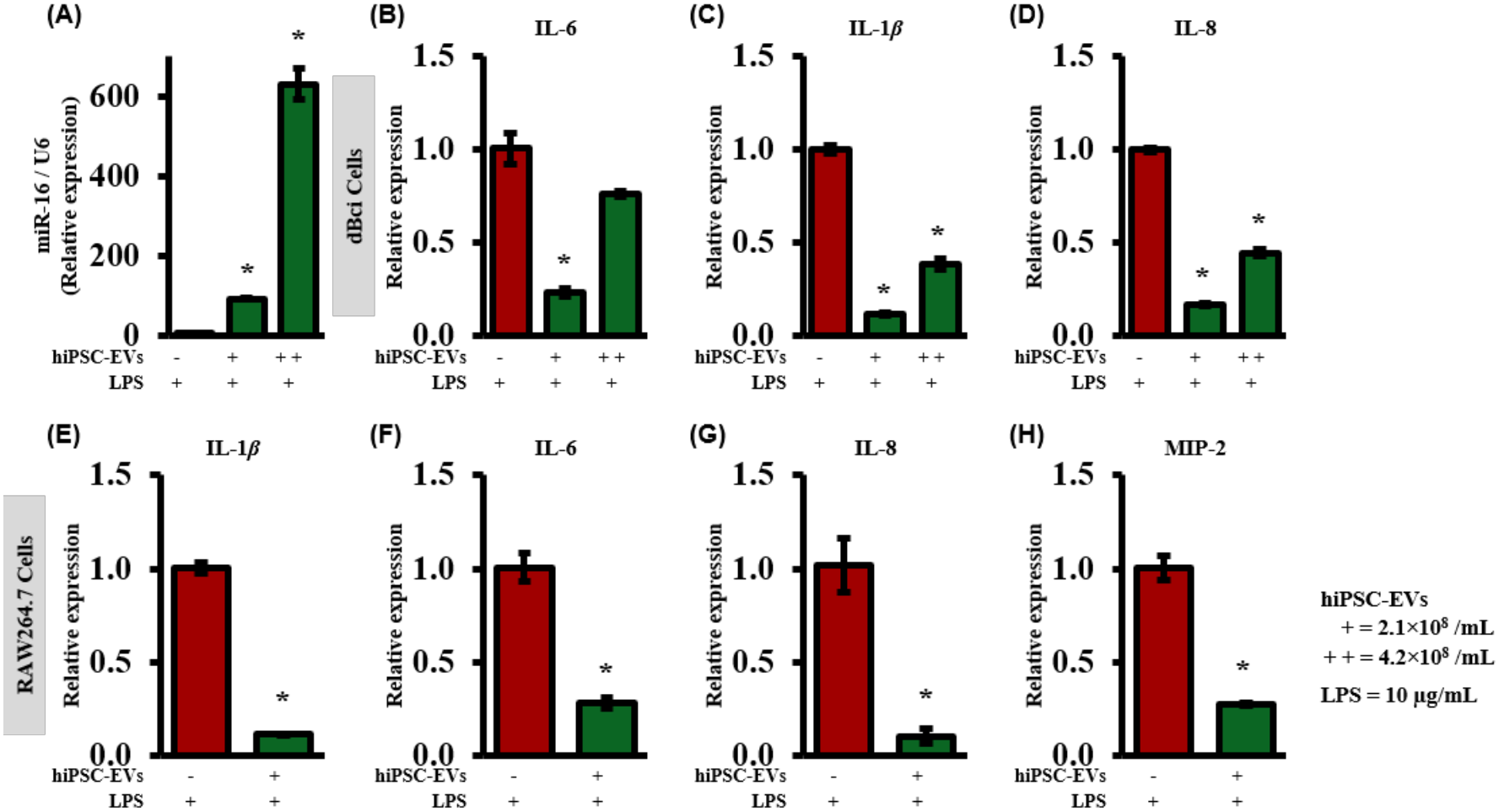
Treatment with hiPSC-EVs increase bronchial epithelial cells and macrophages miR-16-5p and suppress LPS-induced pro-inflammatory gene expression. (A–D) Bronchial epithelial cells were stimulated with LPS (10 µg/mL) for 6 h in the absence (−) or presence of hiPSC-EVs at 2.1 × 10⁸ particles/mL (+) or 4.2 × 10⁸ particles/mL (++). **(A)** miR-16-5p expression was measured from the epithelial cell lysates by RT-qPCR and normalized to U6 snRNA; **(B)** IL-6, **(C)** IL-1β and **(D)** IL-8 mRNA expression was measured in the same cell lysates. **(E–H)** Macrophages were stimulated with LPS (10 µg/mL) for 24 h in the absence (−) or presence (+) of hiPSC-EVs (2.1 × 10⁸ particles/mL), and **(E)** IL-1β, **(F)** IL-6, **(G)** IL-8 and **(H)** MIP-2 mRNA expression was measured. mRNA expression was normalized to β-actin. All values are expressed relative to LPS-stimulated cells without exosomes. Data are mean ± SEM. *p < 0.05 vs LPS.

### EV-derived from hiPSC persist systemically and accumulate progressively in the heart-lung region

To characterize the *in vivo* biodistribution and persistence of hiPSC-EVs^50^, Near IR-labeled hiPSC-EVs (10¹¹ particles) were administered to C57BL/6J mice via retro-orbital injection and tracked longitudinally by IVIS imaging over an 11-day period (**Figure 3A**). Whole-body imaging confirmed a detectable near-infrared signal from 24 hours post-injection, with fluorescence distributed broadly across the thoracic and abdominal regions and persisting throughout the entire observation window (**Figure 3B**). *Ex vivo* organ imaging at the study end-point revealed hiPSC-EVs accumulation across all major organs, with the highest radiant efficiency observed in the liver and spleen, consistent with mononuclear phagocyte system-mediated clearance as the predominant route of exosome uptake following systemic delivery (**Figure 3C**)^50^. Detectable signal was also present in the lung, heart, kidney, and brain, indicating broad systemic distribution. Quantitative analysis of the heart and lung region of interest demonstrated a progressive increase in average radiant efficiency over time (**Figure 3D**). Signal was lowest at 24 hours (35.3 ± 5.9%), rising markedly by 72 hours (74.6 ± 16.6%), and reaching a peak at day 7 (86.9 ± 12.3%), with no appreciable decline observed through day 11 (83.3 ± 10.5%; mean ± SEM; n = 5 per time point). This sustained cardiopulmonary retention over 11 days is consistent with prior reports of preferential EV accumulation in highly vascularized tissues following intravenous delivery ^50 51^ and supports the potential of hiPSC-derived exosomes as a systemically stable, long-circulating therapeutic vehicle.

**Figure 3.**
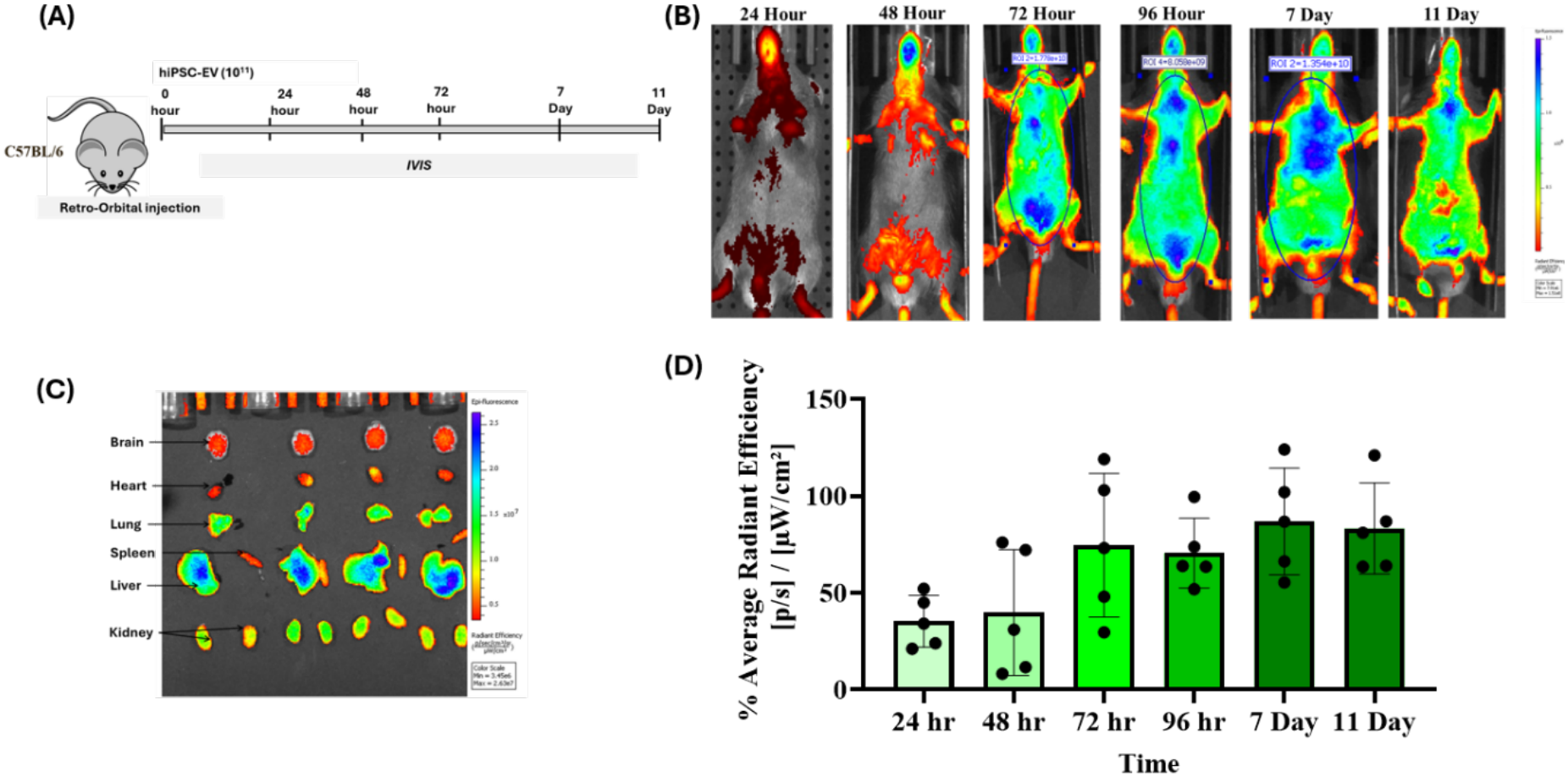
Biodistribution and persistence of hiPSC-EVs after systemic delivery in mice. **(A)** Experimental design. Near-infrared-labelled hiPSC-EVs (ExoGlow-Vivo Near IR; 10¹¹ particles) were administered to C57BL/6J mice by retro-orbital injection and imaged longitudinally by IVIS over 11 days. **(B)** Representative whole-body fluorescence images at 24 h, 48 h, 72 h, 96 h, 7 days and 11 days after injection; ellipses indicate the regions of interest (ROI) used for quantification. **(C)** Representative *ex vivo* fluorescence images of brain, heart, lung, spleen, liver and kidney collected at the study endpoint. **(D)** Average radiant efficiency (p/s/cm²/sr per µW/cm²) of the heart and lung ROI over time, expressed as a percentage. Data are mean ± SEM; (n = 5).

### Effects of hiPSC-EVs on pulmonary histopathology in a murine model of LPS-induced acute lung injury

To evaluate efficacy *in vivo*, hiPSC-EVs (10¹¹ particles) were administered retro-orbitally to C57BL/6J mice 9 h before intraperitoneal LPS challenge (15 mg/kg), and lungs were harvested at 18 h (**Figure 4A**). LPS challenge produced a marked loss of body weight relative to control (p < 0.0001), and this loss was significantly attenuated in hiPSC-EVs-treated mice (p < 0.05 versus LPS alone; **Supplementary Figure 1A**). Lung wet weight was increased by LPS relative to control (p < 0.01) and remained elevated in the LPS + hiPSC-EVs group (p < 0.05 versus control), with no significant difference between the LPS and LPS + hiPSC-EVs groups (**Supplementary Figure 1B**). LPS challenge significantly downregulate miR-16-5p expression in the lung relative to control group (p < 0.05), whereas lungs from LPS + hiPSC-EVs-treated mice showed significantly higher miR-16-5p expression than both control and LPS-alone groups (2.4-fold versus control; p < 0.01; **Figure 4B**), consistent with intra-pulmonary delivery of the hiPSC-EVs miR-16-5p cargo. Qualitative assessment of H&E-stained lung sections confirmed the expected injury phenotype. Sections from control animals showed normal alveolar architecture, with open airspaces and thin, intact alveolar septa (**Figure 4C**). LPS challenge produced characteristic features of ALI, including alveolar septal thickening, interstitial edema and prominent inflammatory cell infiltration (**Figure 4D**). Lungs from hiPSC-EVs-treated mice showed a qualitative reduction in inflammatory infiltrate and less pronounced septal thickening relative to the LPS group (**Figure 4E**). To quantify these changes, nuclei were segmented using CellViT++ (SAM-H backbone, PanNuke-trained classifier) across curated regions of interest (ROIs), one per animal (control, n = 4 in **Figure 4F** and n = 5 in **Figure 4G**; LPS, n = 3; LPS + hiPSC-EVs, n = 4). Inflammatory cell density was significantly increased in LPS-challenged lungs relative to controls (p < 0.05; **Figure 4F**). In LPS + hiPSC-EVs-treated lungs, inflammatory cell density was numerically lower than in the LPS group but did not differ significantly from either the LPS or control group (**Figure 4F**). Airspace P90 area was numerically reduced in the LPS group relative to control (p = 0.0524), with partial recovery in the LPS + hiPSC-EVs group (p = 0.2935 versus LPS); no comparison reached statistical significance (**Figure 4G**). Together, these data show that hiPSC-EVs pre-treatment restores and upregulates miR-16-5p expression in the lung following LPS challenge, accompanied by a qualitative improvement in lung pathology and a non-significant trend toward reduced inflammatory cell density at this time point.

**Figure 4.**
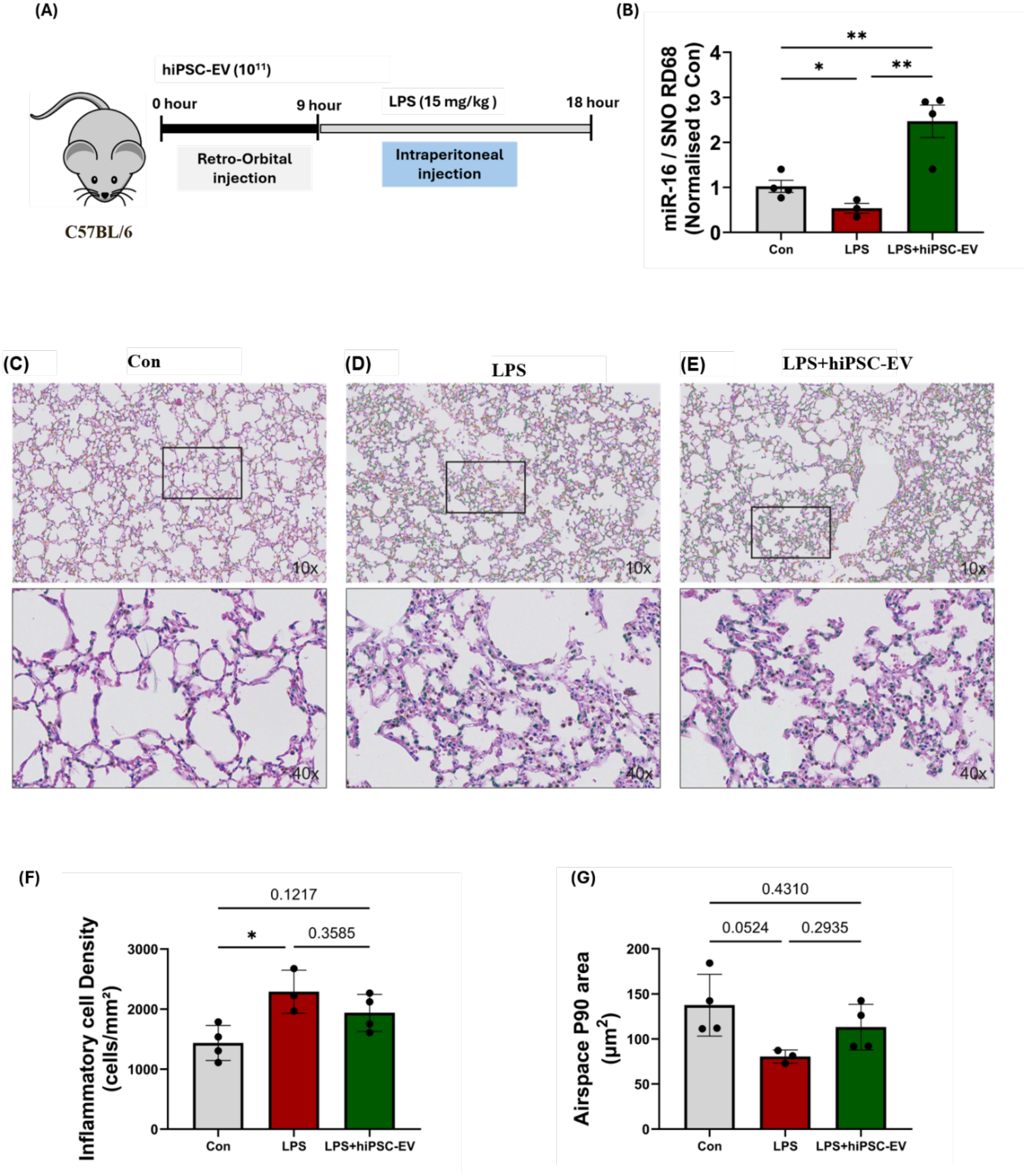
**hiPSC-EVs pre-treatment upregulates miR-16-5p in the lung and protects from LPS-induced acute lung injury. (A) Experimental design**. C57BL/6J mice received hiPSC-EVs (10¹¹ particles) by retro-orbital injection at 0 h, followed by intraperitoneal LPS (15 mg/kg) at 9 h; lungs were harvested at 18 h. **(B)** Lung miR-16-5p expression measured by RT-qPCR, normalized to SNORD68 and expressed relative to control (Con). **(C–E)** Representative H&E-stained lung sections from **(C)** control, **(D)** LPS and **(E)** LPS + hiPSC-EVs (LPS+hiPSC-EVs) mice; upper panels, 10× magnification; lower panels, 40× magnification of the boxed regions. **(F)** Inflammatory cell density (cells/mm²) quantified by CellViT++ nuclear segmentation. **(G)** Airspace P90 area (µm²), the 90th percentile of alveolar airspace area. Bars represent mean ± SEM. Each dot represents an individual animal (B: Con, n = 4; LPS, n = 3; LPS+ hiPSC-EVs, n = 4. F: Con, n = 4; LPS, n = 3; LPS+Exo, n = 4. G: Con, n = 5; LPS, n = 3; LPS+Exo, n = 4); one region of interest was analyzed per animal in **F** and **G**. Statistical significance was determined by one-way ANOVA with Tukey’s multiple-comparisons test. *p < 0.05, **p < 0.01; ns, not significant.

### EV-derived from hiPSC reduces pro-inflammatory cytokine concentrations in LPS-induced inflammation

LPS administration significantly elevated the levels of key pro-inflammatory cytokines compared to control, with IL-6 showing the most dramatic induction (1671-fold, p < 0.0001) followed by IL-17A (22-fold, p < 0.01), IL-1β (4.1-fold, p < 0.05), and IL-1α (2.8-fold, p < 0.05) **(Figure 5A–D).** TNF-α and IFN-γ showed modest induction (2.6- and 2.1-fold, respectively) that did not reach significance (**Figure 5E–F)**. hiPSC-EVs pre-treatment profoundly attenuated LPS-induced pro-inflammatory cytokine production: IL-17A was reduced by 94% (p < 0.05), IL-1β by 79% (p < 0.01), IL-6 by 88% (p < 0.0001), IL-1α by 79% (p < 0.01), and IFN-γ by 76% (p < 0.05) relative to LPS alone. TNF-α showed a 64% reduction that did not reach statistical significance. These findings show that hiPSC-EVs pre-treatment lowered LPS-induced pro-inflammatory cytokine concentrations in lavage fluid; NF-κB and inflammasome activity were not measured.

**Figure 5.**
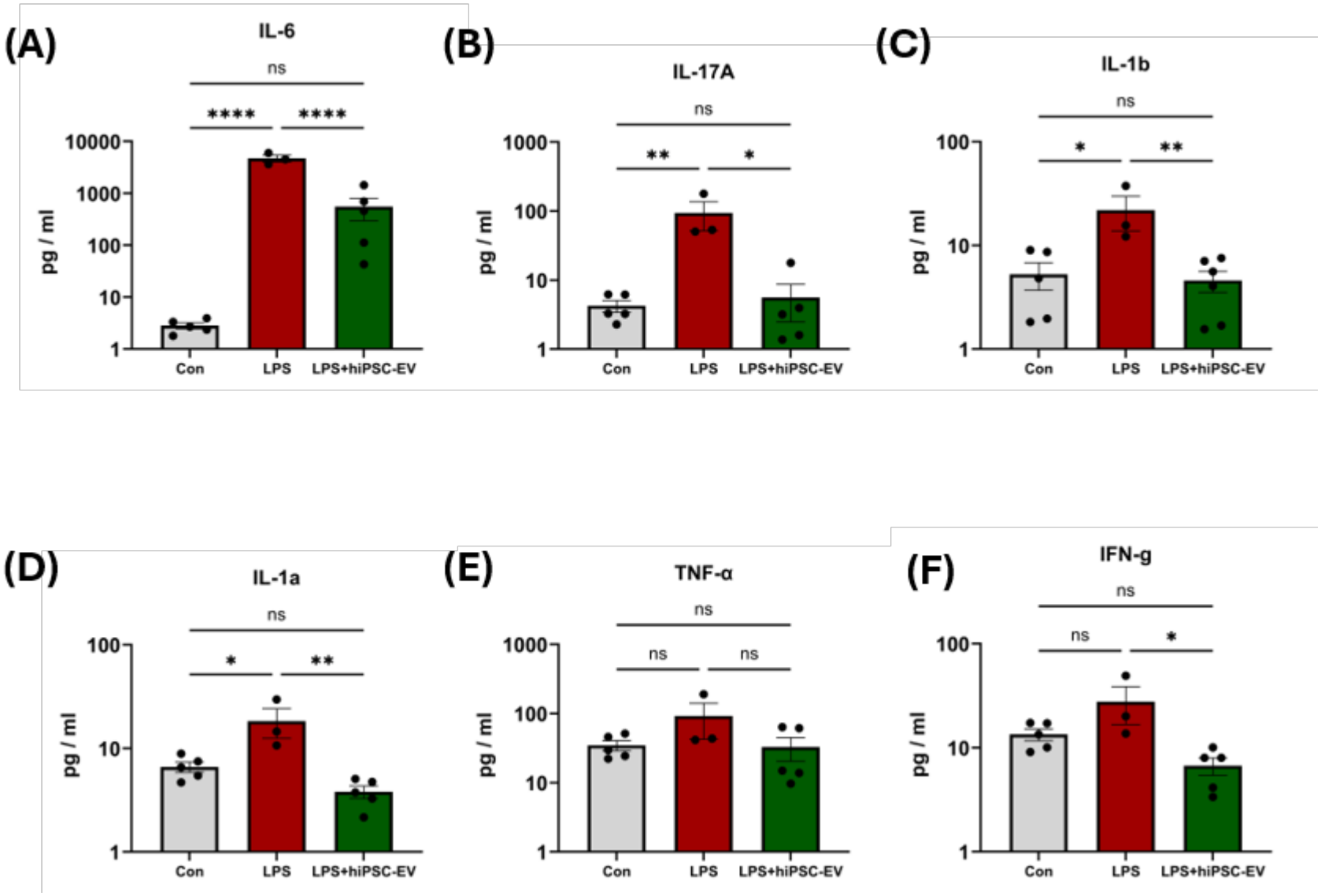
hiPSC-EVs pre-treatment attenuates LPS-induced pro-inflammatory cytokines in bronchoalveolar lavage (BAL) fluid. C57BL/6J mice received hiPSC-EVs (10¹¹ particles, retro-orbital) 9 h before intraperitoneal LPS challenge (15 mg/kg), and BAL fluid was collected 18 h after LPS for Luminex multiplex cytokine profiling. Concentrations (pg/ml) of **(A)** IL-6, **(B)** IL-17A, **(C)** IL-1β, **(D)** IL-1α, **(E)** TNF-α and **(F)** IFN-γ in control (Con), LPS and LPS + hiPSC-EVs groups, plotted on a log_10_ scale. Bars represent mean ± SEM; each dot represents an individual animal (n = 3–5 per group; values excluded from the analysis are not plotted). Statistical significance was determined by one-way ANOVA followed by Tukey’s multiple-comparisons test in GraphPad Prism (version 10.4.2). *p < 0.05, **p < 0.01, ****p < 0.0001; ns, not significant.

### EV-derived from hiPSC reduces chemokine concentrations in LPS-induced inflammation

LPS induced a robust chemokine response, with KC/CXCL1 (504-fold, p < 0.01), MCP-1/CCL2 (89-fold, p < 0.01), MIP-1β/CCL4 (88-fold, p < 0.001), Eotaxin/CCL11 (85-fold, p < 0.01), RANTES/CCL5 (32-fold, p < 0.001), and MIP-1α/CCL3 (21-fold, p < 0.0001) all significantly elevated compared to control **(Figure 6A–F)**. hiPSC-EVs pre-treatment resulted in the most striking reductions within this category: MCP-1 was reduced by 95% (p < 0.01), Eotaxin by 92% (p < 0.01), MIP-1β by 90% (p < 0.001), KC by 89% (p < 0.05), RANTES by 84% (p < 0.001), and MIP-1α by 60% (p < 0.01). The near-complete suppression of chemokine production suggests that hiPSC-EVs may substantially impair the recruitment of neutrophils (KC), monocytes/macrophages (MCP-1, MIP-1α/β), and eosinophils (Eotaxin) to sites of inflammation **(Figure 6A–F).**

**Figure 6.**
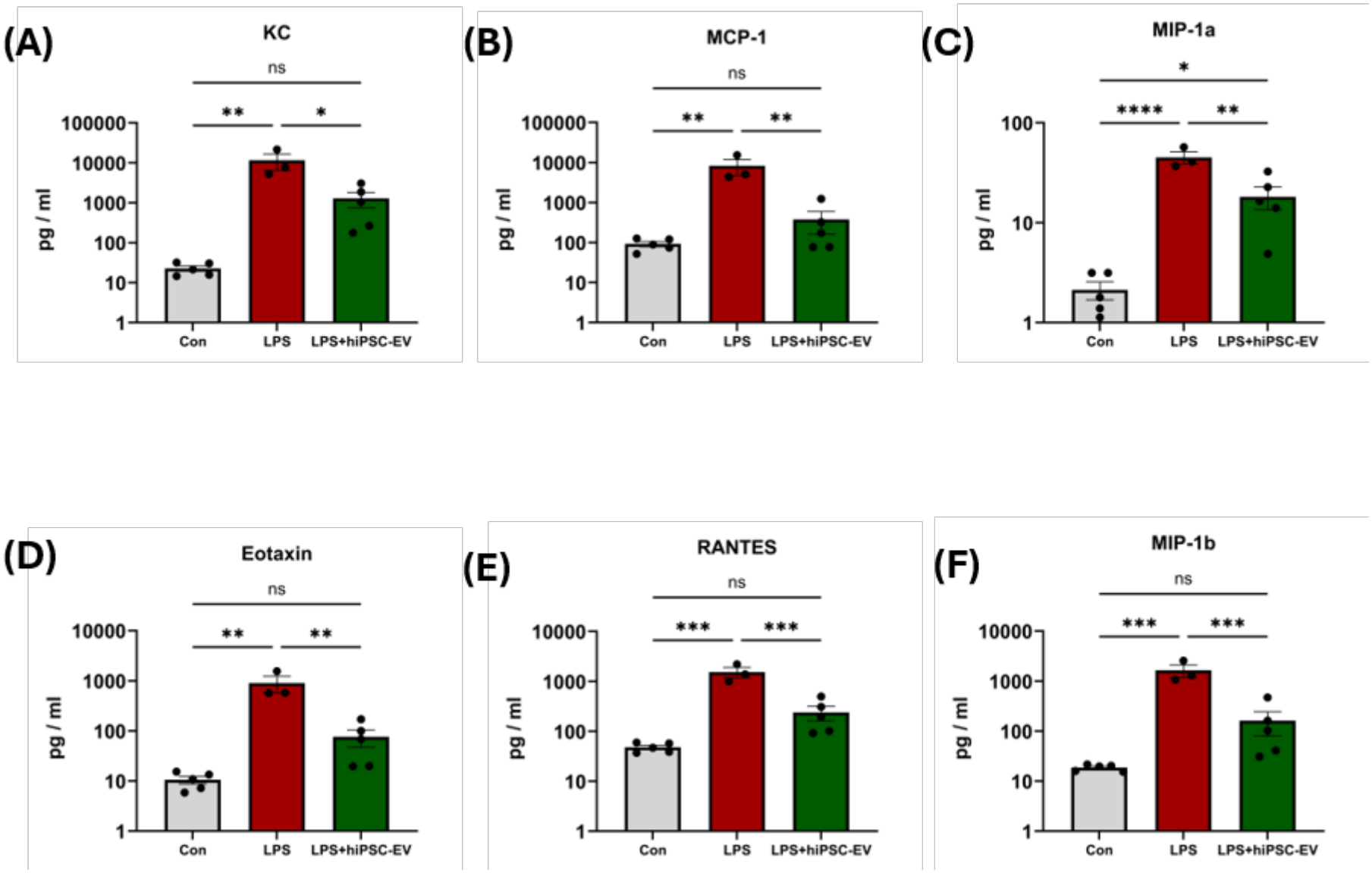
hiPSC-EVs pre-treatment attenuates LPS-induced chemokines in bronchoalveolar lavage (BAL) fluid. C57BL/6J mice received hiPSC-EVs (10¹¹ particles, retro-orbital) 9 h before intraperitoneal LPS challenge (15 mg/kg), and BAL fluid was collected 18 h after LPS for Luminex multiplex cytokine profiling. Concentrations (pg/ml) of **(A)** KC/CXCL1, **(B)** MCP-1/CCL2, **(C)** MIP-1α/CCL3, **(D)** Eotaxin/CCL11, **(E)** RANTES/CCL5 and **(F)** MIP-1β/CCL4 in control (Con), LPS and LPS + hiPSC-EVs groups, plotted on a log_10_ scale. Bars represent mean ± SEM; each dot represents an individual mouse (n = 3–5 per group; values excluded from the analysis are not plotted). Statistical significance was determined by one-way ANOVA followed by Tukey’s multiple-comparisons test in GraphPad Prism (version 10.4.2). *p < 0.05, **p < 0.01, ***p < 0.001, ****p < 0.0001; ns, not significant.

### EV-derived from hiPSC mitigates hematopoietic growth factor concentrations in LPS-induced inflammation

Analysis of the hematopoietic secretome highlighted hiPSC-EVs as potential inhibitors of the “emergency granulopoiesis” axis. G-CSF levels were substantially upregulated following LPS challenge.10 pg/ml from a control baseline of 55.78 pg/ml. hiPSC-EVs treatment significantly blunted this response, lowering the mean concentration to 8297.17 pg/ml (p < 0.001) **(Figure 7A)**. Additionally, hiPSC-EVs reduced GM-CSF levels from 33.84 pg/ml to 11.66 pg/ml (p < 0.05) **(Figure 7B)** and IL-3 levels from 6.26 pg/ml to 2.28 pg/ml (p < 0.05) **(Figure 7C)**.

**Figure 7.**
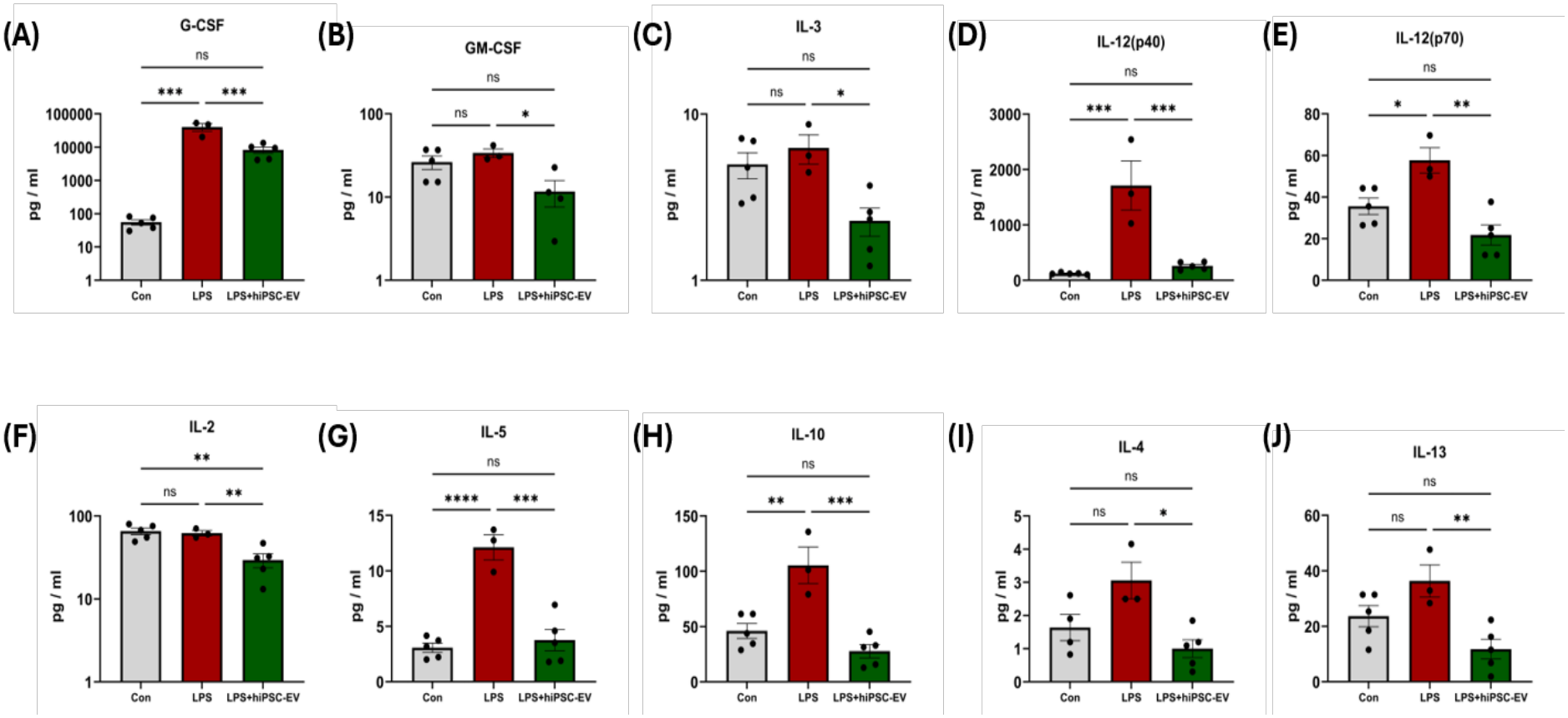
hiPSC-EVs pre-treatment attenuates LPS-induced hematopoietic growth factors, Th1-associated, Th2-associated and regulatory cytokines in bronchoalveolar lavage (BAL) fluid. C57BL/6J mice received hiPSC-EVs (10¹¹ particles, retro-orbital) 9 h before intraperitoneal LPS challenge (15 mg/kg), and BAL fluid was collected 18 h after LPS for Luminex multiplex cytokine profiling. Concentrations (pg/ml) of **(A)** G-CSF, **(B)** GM-CSF, **(C)** IL-3, **(D)** IL-12(p40), **(E)** IL-12(p70), **(F)** IL-2, **(G)** IL-5, **(H)** IL-10, **(I)** IL-4 and **(J)** IL-13 in control (Con), LPS and LPS + hiPSC-EVs groups; panels **A–C** and **F** are plotted on a log_10_ scale and panels **D, E** and **G–J** on a linear scale. Bars represent mean ± SEM; each dot represents an individual mouse (n = 3–5 per group; values excluded from the analysis are not plotted). Statistical significance was determined by one-way ANOVA followed by Tukey’s multiple-comparisons test in GraphPad Prism (version 10.4.2). *p < 0.05, **p < 0.01, ***p < 0.001, ****p < 0.0001; ns, not significant.

### hiPSC-EVs suppress IL-12 and IL-2, consistent with reduced Th1 polarization and T-cell responses in LPS-induced inflammation

hiPSC-EVs also influenced markers of adaptive immunity and Th1-type polarization. The levels of IL-12(p40), which rose to 1711.68 pg/ml after LPS challenge, were significantly reduced to 260.94 pg/ml by hiPSC-EVs treatment (p < 0.001) **(Figure 7D)**. Similarly, IL-12(p70) concentrations were lowered from 57.67 pg/ml to 21.75 pg/ml (p < 0.01) **(Figure 7E)**. Furthermore, IL-2 levels-a key driver of T-cell proliferation, were significantly reduced from a baseline-comparable 62.10 pg/ml in the LPS group down to 29.38 pg/ml in the hiPSC-EVs cohort (p < 0.01) **(Figure 7F)**, suggesting that hiPSC-EVs may mitigate the subsequent T-cell-mediated response in the inflamed lung. IL-9 remained below the limit of detection (mean 0 pg/ml) in all groups (**Supplementary Figure 2**).

### hiPSC-EVs reduce Th2-associated and regulatory cytokine concentrations in LPS-induced inflammation

In addition to suppressing pro-inflammatory mediators, hiPSC-EVs attenuated the levels of cytokines associated with Th2 responses and immune regulation. Significant reductions were observed in IL-5, which dropped from 12.12 pg/ml in the LPS group to 3.75 pg/ml in the hiPSC-EVs group (p < 0.001) **(Figure 7G)**, and IL-10, which rose to 105.40 pg/ml after LPS but was lowered to 27.72 pg/ml by hiPSC-EVs (p < 0.001) **(Figure 7H)**. IL-4 levels were also reduced from 3.05 pg/ml to 1.00 pg/ml (p < 0.05) **(Figure 7I)**, and IL-13 concentrations fell from 36.33 pg/ml to 11.76 pg/ml (p < 0.01) **(Figure 7J)**.

## Discussion

In this study, hiPSC-EVs cargo miR-16-5p suppressed LPS-induced inflammatory mediators in bronchial epithelial cells, macrophages and in the lungs of LPS-induced mice. Intracellular and lung upregulates miR-16-5p expression following hiPSC-EVs treatment, consistent with transfer of the vesicular cargo from the EVs to the target organ, and treated mice exhibited reduced BAL concentrations of cytokines, chemokines and hematopoietic growth factors. ALI and ARDS have no approved therapy aimed at the inflammatory cascade^6^, and blocking a single mediator shows limited efficacy in inflammatory lung disease^11–15^. A cell-free vesicle approach, such us hiPSC-EVs used in this study, that delivers a regulator acting on several nodes of that cascade therefore addresses a gap that single-target approaches have not closed.

Reduced miR-16-5p expression is documented in COVID-19 infection and idiopathic pulmonary fibrosis^23,24^, and elevated circulating miR-16-5p at admission is associated with decreased 30-day mortality in community-acquired pneumonia^28^. miR-16-5p overexpression reduces TNF-α, IL-1β and IL-6 in LPS-stimulated bronchial epithelial cells by targeting TLR4^29^, miR-16-5p delivered in PEG-liposomes reduces airway inflammation and fibrosis in asthmatic rats through TGF-β1/Smad3^30^, and exosomal miR-16-5p attenuates bleomycin-induced fibrosis through the mTORC2-SPARC axis^32^. Our current data extend these reports in a clinically viable way to acute endotoxin-driven lung inflammation and to a human iPSC vesicle source, with activity *in vitro*, using airway epithelial cells, in macrophages and *in vivo*. Prior vesicular miR-16-5p work addressed bleomycin-induced fibrosis^32^; the acute injury setting has not been tested. The breadth of the response, covering IL-1β, IL-6, IL-17A, CXC and CC chemokines, and G-CSF and GM-CSF, is compatible with a regulator acting at the level of

TLR4–NF-κB signalling, whose duration and intensity determine injury severity^10,11^; in this study the direct link was not tested. The clearest mechanistic thread runs through the IL-8/KC axis. KC/CXCL1, the murine counterpart of human IL-8^52^, exhibited the greatest LPS-induced fold change of any chemokine quantified in lavage and was among the most markedly attenuated by hiPSC-EVs, paralleling the reduced IL-8 expression in airway epithelial cells. This is the axis we reported previously, in which miR-16-5p inhibits IL-8 in cystic fibrosis airway epithelium^49^, and pharmacological IKK inhibition likewise attenuates lavage KC concentrations in endotoxin-induced lung injury^11^. Convergence of the *in vitro* and *in vivo* data on this axis makes IL-8/KC the better-supported candidate node for miR-16-5p action in this model (Figures 5-7).

Interestingly, some of the analytes do not fit a simple anti-inflammatory profile. For example, IL-10 concentrations were reduced in hiPSC-EVs-treated mice relative to animals administered LPS alone, as were those of IL-4, IL-5 and IL-13. Because IL-10 is itself induced as a feedback response to endotoxin^53^, the most parsimonious interpretation is that an attenuated inflammatory drive diminished this compensatory signal; our data do not support an IL-10-dependent mechanism of lung pathophysiology. TNF-α was reduced without reaching significance, but LPS elicited only modest TNF-α induction at 18 h, and TNF-α usually peaks within hours of LPS exposure^54^, so a single late time point is poorly placed to detect an effect. Inflammatory cell density was not significantly lower in treated lungs at 18 h despite reduced KC/CXCL1 and G-CSF concentrations. Cytokine suppression may precede neutrophil clearance, but the quantitative histology rests on few regions of interest and cannot settle the order of events. The biphasic response in dBCi cells, with partial loss of suppression at the higher dose, also means that the dose-response relationship in vivo remains unmapped.

There are few limitations were observed in this current study. First, we did not use miR-16-5p mimic to upregulate miR-16-5p only, neither we depleted miR-16a-5p from the hiPSC-EVs. The future direction is to test whether protection depends on miR-16-5p, using vesicles depleted of miR-16-5p or loaded with an anti-miR-16-5p by electroporation^55,56^. The rationale is to harness the therapeutic potential of hiPSC-EVs, and not a nanoparticle based miRNA-delivery approach, as a whole to reduce lung inflammation and protect against inflammation-induced pulmonary injury. miR-302a was the most abundant cargo miR, so other mRNAs or miRNAs, vesicular proteins or co-isolated non-vesicular material could contribute. The dose-dependent increase in recipient-cell miR-16-5p and the concomitant increase in pulmonary miR-16-5p support delivery of this cargo, but not that miR-16-5p causes the effect, and this is the main uncertainty in our conclusion. Second, hiPSC-EVs were administered 9 hours before a single LPS challenge and lungs were harvested at a single time point, so the design tests prevention, not treatment of established injury, and intraperitoneal LPS models systemic endotoxemia more than direct lung injury. Administration after LPS challenge, with a time course spanning early cytokine induction and neutrophil clearance, would then test treatment rather than prevention. If miR-16-5p dependence and post-injury efficacy are confirmed, the same preparations could be tested in LPS/bleomycin models to ask whether early suppression of inflammation limits later fibrosis, which the present data do not address. Third, the quantitative histology used one region of interest per animal (3 to 5 animals per group) and is exploratory. The cytokine and chemokine data do not depend on these regions and carry the efficacy conclusion; the histology is supportive only.

Our data demonstrate a promising therapeutic approach, where hiPSC-EVs are a candidate cell-free carrier of miR-16-5p against acute lung inflammation. iPSC-derived EVs are reported to be safer and more effective than the parent cells for cardiac repair ^48^. After systemic administration, radiant efficiency was greatest in liver and spleen, as reported for other EV sources^50^, whereas the cardiopulmonary signal persisted for 11 days. Peptide-based targeting has improved cardiac EV retention^51^, and a similar approach could be tested for the lung. Because EV cargo can be loaded exogenously (engineered), the same platform could in principle carry specific therapeutic RNA payloads, including those matched to an individual patient’s hiPSC line, although no engineered preparation was tested here. We have examined very carefully the batch-to-batch variability in hiPSC-derived EV production (Figure 1). Our hiPSC-EVs batches were reproducible across three independent culture batches in both particle yield and size distribution, and an acellular preparation of this size fraction can be stored and supplied without maintaining cell viability^57^, removing the handling constraints that apply to hiPSC transplantation. Scalable culture and isolation with defined batch-quality thresholds would nonetheless be needed before the dose used here (10¹¹ particles per mouse) could be considered for translation.

Attribution of the effect to hiPSC-EVs cargo is the most immediate requirement. RNA-Seq data from hiPSC-EV lysate showed miR-302a was the most abundant species in our preparations and is unlikely to be inert in this setting, since miR-302a is itself reduced in mice after intraperitoneal LPS and its overexpression attenuates LPS-induced inflammation by targeting IRAK4 upstream of the IKKβ–IκBα–NF-κB pathway^58^, the same axis implicated for miR-16-5p. Because the hiPSC-EVs also carry other small RNAs, proteins and lipids, the contribution of individual cargo classes should be resolved by comparing native vesicles with preparations selectively depleted or enriched for defined species, alongside a non-vesicular control to exclude co-isolated material in accordance with MISEV2023. At the manufacturing stage, three-dimensional bioreactor culture with tangential flow filtration, governed by predefined particle-count and tetraspanin release criteria, would test whether potency is retained at the scale required for repeated dosing. With respect to formulation, sustained release biodegradable polymer carriers could be compared with bolus administration for pulmonary residence time. The route of administration warrants separate consideration, since the biodistribution observed here, in which signal was concentrated in liver and spleen after systemic delivery, argues for evaluating inhaled administration. Nebulized delivery of stem cell-derived exosomes has been shown to be feasible and repeatable in mice and in a large-animal model, with brief daily dosing over consecutive days and uptake concentrated in the lung ^59^. Applying this route to hiPSC-EVs, miR-16-enriched vesicles would deposit the dose at the alveolar surface at which the endotoxin response is initiated, circumvent hepatic and splenic sequestration, and permit repeated administration. Published aerosol characterization supports the feasibility of this route using mesenchymal stromal cell (MSC)-derived exosomes nebulized with a vibrating-mesh device generated a highly respirable aerosol, with approximately 62% of the fine-particle fraction below 5 µm and retention of anti-inflammatory activity after nebulization^60^. Equivalent characterization of hiPSC-EVs, confirmation that vesicle integrity and miR-16-5p content are retained after nebulization, and a head-to-head comparison of inhaled and systemic routes for pulmonary deposition, KC and TNF-α suppression and neutrophil influx would constitute the initial steps. Adequately powered, randomized and blinded studies reported against ARRIVE 2.0 will be required at each step.

## Conclusion

hiPSC-EVs cargo miR-16-5p and, administered prophylactically prior to endotoxin challenge, attenuated LPS-induced pro-inflammatory signalling bronchial epithelial cells, in macrophages and *in vivo* with LPS-induced mouse model. Treated animals exhibited upregulation miR-16-5p in the lung, reduced BAL concentrations of cytokines, chemokines and hematopoietic growth factors, and attenuated loss of body mass; the IL-8/KC chemokine axis was the node concordantly supported by the *in vitro* and *in vivo* study design. Collectively, these data identify hiPSC-derived exosomes as a candidate cell-free vehicle for miR-16-5p delivery in acute lung inflammation, a condition for which effective pharmacotherapy remains lacking.

## Data availability statement

All data generated or analysed during this study are included in this published article (and its Supplementary Information files).

## Acknowledgements

We thank Dr. R.G. Crystal (Cornell Medical College, New York City, NY) for the gift of the hTERT-transformed BCi-NS1.1 basal stem cells.

## Author contributions

HT performs the experiments related hiPSC-EV isolation, characterization, data generation, data analysis, conceptualization, validation, writing original draft, reviewing and editing.

DKS performs *in vitro* experimentation, data analysis, reviewing and editing manuscript draft. Diogo Fróis Vieira: Cellvit and Pannuke lung histology analysis.

RE, VRD and SG performed the Luminex assay and data analysis. DQ cultured hiPSC, reviewing manuscript draft and instrumentation.

RB and SD conceptualization of experiments, securing funding, writing original draft, reviewing and editing.

## Abbreviations

ALI: Acute lung injury
ARDS: Acute respiratory distress syndrome
ANOVA: Analysis of variance
ARRIVE: Animal Research: Reporting of In Vivo Experiments
BAL: Bronchoalveolar lavage
CCL: C-C motif chemokine ligand
CXCL1: C-X-C motif chemokine ligand 1
dBCi: Differentiated BCi-NS1.1 bronchial epithelial cells
EVs: Extracellular vesicles
G-CSF: Granulocyte colony-stimulating factor
GM-CSF: Granulocyte-macrophage colony-stimulating factor
H&E: Hematoxylin and eosin
hiPSC: Human induced pluripotent stem cell
IPF: hiPSC-derived extracellular vesicles (hiPSC-EVs) Idiopathic pulmonary fibrosis
IKK: IκB kinase
IVIS: In Vivo Imaging System
IFN-γ: Interferon gamma
IL: Interleukin
IRAK4: Interleukin-1 receptor-associated kinase 4
KC; CXCL1: Keratinocyte-derived chemokine
LPS: Lipopolysaccharide
MIP: Macrophage inflammatory protein
mTORC2: Mechanistic target of rapamycin complex 2
miR: MicroRNA
MISEV2023: Minimal Information for Studies of Extracellular Vesicles 2023
MCP-1; CCL2: Monocyte chemoattractant protein-1
NF-κB: Nuclear factor kappa-light-chain-enhancer of activated B cells
PBS: Phosphate-buffered saline
RPM: Reads per million
ROI: Region of interest
RANTES; CCL5: Regulated on activation, normal T cell expressed and secreted
RT-qPCR: Reverse transcription quantitative polymerase chain reaction
SPARC: Secreted protein acidic and rich in cysteine
SP-IRIS: Single-particle interferometric reflectance imaging sensing
sEV: Small extracellular vesicle
SNORD68: Small nucleolar RNA, C/D box 68
SEM: Standard error of the mean
Th1/Th2: T helper type 1/type 2
TLR4: Toll-like receptor 4
TGF-β: Transforming growth factor beta
TNF-α: Tumor necrosis factor alpha
U6 snRNA: U6 small nuclear RNA

## Supplementary Figure

**Supplementary Figure 1.**
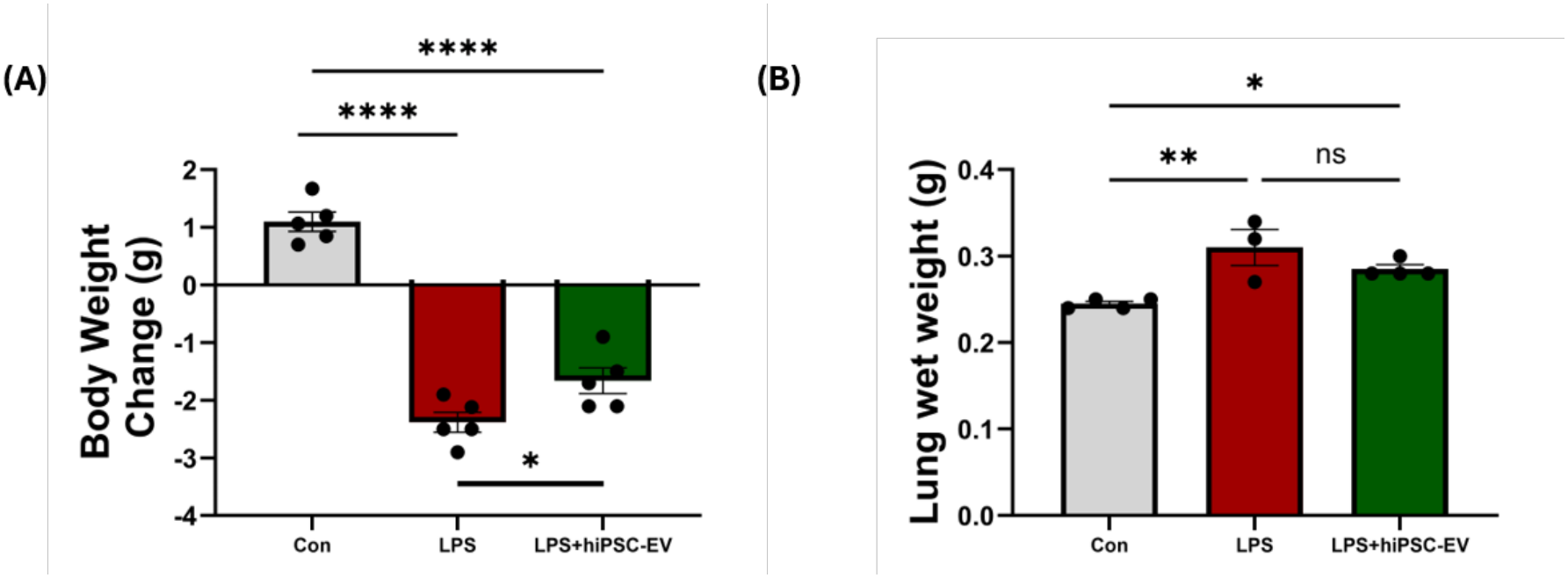
hiPSC-EVs pre-treatment attenuates LPS-induced body weight loss but not the increase in lung wet weight. C57BL/6J mice received hiPSC-EVs (10¹¹ particles) by retro-orbital injection 9 h before intraperitoneal LPS challenge (15 mg/kg); animals were weighed and lungs harvested 18 h after LPS. (A) Change in body weight (g) and (B) lung wet weight (g) in control (Con), LPS and LPS + hiPSC-EVs groups. Bars represent mean ± SEM; each dot represents an individual animal (A: Con, n = 5; LPS, n = 5; LPS+EVs, n = 5. B: Con, n = 4; LPS, n = 3; LPS+EVs, n = 4). Statistical significance was determined by one-way ANOVA with Tukey’s multiple-comparisons test. *p < 0.05, **p < 0.01, ****p < 0.0001; ns, not significant.

**Supplementary Figure 2.**
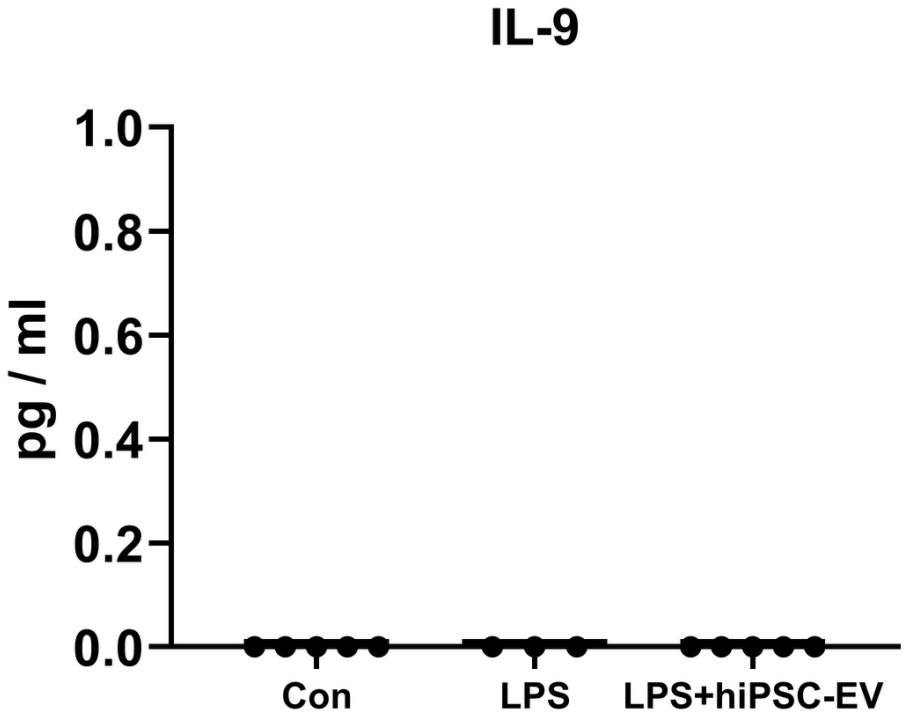
IL-9 was below the limit of detection in bronchoalveolar lavage fluid. C57BL/6J mice received hiPSC-EVs (10¹¹ particles, retro-orbital) 9 h before intraperitoneal LPS challenge (15 mg/kg), and BAL fluid was collected 18 h after LPS for Luminex multiplex cytokine profiling. IL-9 concentration (pg/ml) is shown for control (Con), LPS and LPS + hiPSC-EVs groups; all values were 0 pg/ml. Each dot represents an individual animal (Con, n = 5; LPS, n = 3; LPS+EVs, n = 5).

## References

1. Matuschak, G. M. & Lechner, A. J. Acute lung injury and the acute respiratory distress syndrome: pathophysiology and treatment. Mo. Med. 107, 252–8 (2010).

2. Zhang, Y. et al. Immune cell disorder in viral pneumonia. J. Transl. Med. 24, 884 (2026).

3. Hammad, H. & Lambrecht, B. N. The basic immunology of asthma. Cell 184, 1469– 1485 (2021).

4. Savin, I. A., Zenkova, M. A. & Sen’kova, A. V. Pulmonary Fibrosis as a Result of Acute Lung Inflammation: Molecular Mechanisms, Relevant In Vivo Models, Prognostic and Therapeutic Approaches. Int. J. Mol. Sci. 23, 14959 (2022).

5. Moss, B. J., Ryter, S. W. & Rosas, I. O. Pathogenic Mechanisms Underlying Idiopathic Pulmonary Fibrosis. Annual Review of Pathology: Mechanisms of Disease 17, 515– 546 (2022).

6. Meyer, N. J., Gattinoni, L. & Calfee, C. S. Acute respiratory distress syndrome. Lancet 398, 622–637 (2021).

7. Hu, Q. et al. Extracellular vesicles in the pathogenesis and treatment of acute lung injury. Mil. Med. Res. 9, 61 (2022).

8. Schaible, B., Schaffer, K. E. & Taylor, C. T. Hypoxia, innate immunity and infection in the lung. Respir. Physiol. Neurobiol. 174, 235–243 (2010).

9. Han, W., Joo, M., Everhart, M. B., Yull, F. E. & Blackwell, T. S. Myeloid cells control termination of lung inflammation through the NF-κB pathway. Am. J. Physiol. Lung Cell. Mol. Physiol. 296, L320–L327 (2009).

10. Cheng, D., Han, W., Chen, S. M., Yull, F. E. & Blackwell, T. S. Airway epithelium controls lung inflammation and injury through the NF-κB pathway. Journal of Immunology 178, 6504–6513 (2007).

11. Everhart, M. B., Han, W., Sherrill, T. P., Yull, F. E. & Blackwell, T. S. Duration and intensity of NF-κB activity determine the severity of endotoxin-induced acute lung injury. Journal of Immunology 176, 4995–5005 (2006).

12. Chavda, V. P., Bezbaruah, R., Ahmed, N., Gadanec, L. K. & Apostolopoulos, V. Proinflammatory Cytokines in Chronic Respiratory Diseases and Their Management. Cells 14, (2025).

13. Liu, N., Ma, W., Jing, Q., Xiao, L. & Li, Z. PROTECTIVE MECHANISM OF ALLEVIATING LUNG INJURY BY INHIBITING NF-кB PATHWAY. J. Mech. Med. Biol. 23, (2023).

14. O’Boyle, G. The yin and yang of chemokine receptor activation. Br. J. Pharmacol. 166, 895–897 (2012).

15. Cazzola, M., Ora, J., Cavalli, F., Rogliani, P. & Gabriella Matera, M. G. An overview of the safety and efficacy of monoclonal antibodies for the chronic obstructive pulmonary disease. Biologics 15, 363–374 (2021).

16. Palanisamy, V., Jakymiw, A. G., van Tubergen, E. A., D’Silva, N. J. & Kirkwood, K. L. Control of cytokine mRNA expression by RNA-binding proteins and microRNAs. J. Dent. Res. 91, 651–658 (2012).

17. Nejad, C., Stunden, H. J. & Gantier, M. P. A guide to miRNAs in inflammation and innate immune responses. FEBS Journal 285, 3695–3716 (2018).

18. Baulina, N., Kulakova, O. G. & Favorova, O. O. MicroRNAs: The role in autoimmune inflammation. Acta Naturae 8, 21–33 (2016).

19. Vaz, C., Mer, A. S., Bhattacharya, A. & Ramaswamy, R. Micrornas modulate the dynamics of the NF-κB signaling pathway. PLoS One 6, (2011).

20. Taganov, K. D., Boldin, M. P., Chang, K. & Baltimore, D. NF-κB-dependent induction of microRNA miR-146, an inhibitor targeted to signaling proteins of innate immune responses. Proc. Natl. Acad. Sci. U. S. A. 103, 12481–12486 (2006).

21. Kingsley, S. M. K. & Bhat, B. V. Role of MicroRNAs in the development and function of innate immune cells. Int. Rev. Immunol. 36, 154–175 (2017).

22. Moschos, S. A., Williams, A. E., Perry, M. M., Belvisi, M. G. & Lindsay, M. A. Expression profiling in vivo demonstrates rapid changes in lung microRNA levels following lipopolysaccharide-induced inflammation but not in the anti-inflammatory action of glucocorticoids. BMC Genomics 8, (2007).

23. Guiot, J., Henket, M. A., Remacle, C., Louis, R. E. & Njock, M. S. Systematic review of overlapping microRNA patterns in COVID-19 and idiopathic pulmonary fibrosis. Respir. Res. 24, (2023).

24. Eyileten, C. et al. Thrombosis-related circulating miR-16-5p is associated with disease severity in patients hospitalised for COVID-19. RNA Biol. 19, 963–979 (2022).

25. Liang, H., Xu, C., Pan, Z., Shan, H. & Du, Z. The antifibrotic effects and mechanisms of microRNA-26a action in idiopathic pulmonary fibrosis. Molecular Therapy 22, 1122– 1133 (2014).

26. Lou, L., Tian, M., Chang, J., Li, F. & Zhang, G. MiRNA-192-5p attenuates airway remodeling and autophagy in asthma by targeting MMP-16 and ATG7. Biomedicine and Pharmacotherapy 122, (2020).

27. Zhong, J., Liu, M., Chen, S., Li, F. & Li, C. Study of the Regulatory Mechanism of miR-26a-5p in Allergic Asthma. Cells 12, (2023).

28. Galvan-Roman, J. M., Lancho-Sánchez, Á., Luquero-Bueno, S., Ortega-Gómez, M. C. & Aspa Marco, F. J. Usefulness of circulating microRNAs miR-146a and miR-16-5p as prognostic biomarkers in community-acquired pneumonia. PLoS One 15, (2020).

29. Li, X., Chu, Q. & Wang, H. MicroRNA-16 regulates lipopolysaccharide-induced inflammatory factor expression by targeting TLR4 in normal human bronchial epithelial cells. Exp. Ther. Med. 22, 982 (2021).

30. She, W. et al. miR-16-5p Attenuated Airway Inflammation and Pulmonary Fibrosis of Asthma Rats by Regulating the TGF-β1/Smad3 Signaling. Biotechnol. Appl. Biochem. 73, 1523–1532 (2026).

31. Kadota, T., et al. Human bronchial epithelial cell-derived extracellular vesicle therapy for pulmonary fibrosis via inhibition of TGF-β-WNT crosstalk. J. Extracell. Vesicles 10, (2021).

32. Inomata, M. et al. Rictor-targeting exosomal microRNA-16 ameliorates lung fibrosis by inhibiting the mTORC2-SPARC axis. Exp. Cell Res. 398, 112416 (2021).

33. Krylova, S. V & Feng, D. The Machinery of Exosomes: Biogenesis, Release, and Uptake. Int. J. Mol. Sci. 24, (2023).

34. Son, J. P. Mesenchymal Stem Cell-Extracellular Vesicle Therapy for Stroke: Scalable Production and Imaging Biomarker Studies. Stem Cells Transl. Med. 12, 459–473 (2023).

35. Steppan, J. Exercise, vascular stiffness, and tissue transglutaminase. J Am Heart Assoc 3, e000599 (2014).

36. Hörst, F. CellViT: Vision Transformers for precise cell segmentation and classification. Med Image Anal 94, 103143 (2024).

37. Gamper, J. PanNuke: An Open Pan-Cancer Histology Dataset for Nuclei Instance Segmentation and Classification. in European Congress on Digital Pathology (2019).

38. Li, S. Mechanistic basis of excitation-contraction coupling in human pluripotent stem cell-derived ventricular cardiomyocytes revealed by Ca2+ spark characteristics: direct evidence of functional Ca2+-induced Ca2+ release. Heart Rhythm 11, 133–140 (2014).

39. Chhoy, P. Protocol for the separation of extracellular vesicles by ultracentrifugation from in vitro cell culture models. STAR Protoc. 2, (2021).

40. Skryabin, G. O. Comparison of Methods for Concentration Assessment of Extracellular Vesicles Isolated from Different Biological Fluids. Biochemistry (Moscow) 90, 1376–1387 (2025).

41. Bravo-Miana, R. D. C. Tetraspanins, GLAST and L1CAM Quantification in Single Extracellular Vesicles from Cerebrospinal Fluid and Serum of People with Multiple Sclerosis. Biomedicines 12, (2024).

42. Walters, M. S. et al. Generation of a human airway epithelium derived basal cell line with multipotent differentiation capacity. Respir. Res. 14, 135 (2013).

43. Welsh, J. A. et al. Minimal information for studies of extracellular vesicles (MISEV2023): From basic to advanced approaches. J Extracell Vesicles 13, e12404 (2024).

44. Théry, C., Amigorena, S., Raposo, G. & Clayton, A. Isolation and characterization of exosomes from cell culture supernatants and biological fluids. Curr Protoc Cell Biol Chapter 3, Unit 3.22 (2006).

45. Breitwieser, K. et al. Detailed Characterization of Small Extracellular Vesicles from Different Cell Types Based on Tetraspanin Composition by ExoView R100 Platform. Int J Mol Sci 23, (2022).

46. Kowal, J. et al. Proteomic comparison defines novel markers to characterize heterogeneous populations of extracellular vesicle subtypes. Proc Natl Acad Sci U S A 113, E968–E977 (2016).

47. Raposo, G. & Stoorvogel, W. Extracellular vesicles: exosomes, microvesicles, and friends. J Cell Biol 200, 373–383 (2013).

48. Adamiak, M. et al. Induced Pluripotent Stem Cell (iPSC)-Derived Extracellular Vesicles Are Safer and More Effective for Cardiac Repair Than iPSCs. Circ Res 122, 296–309 (2018).

49. Kumar, P. et al. miR-16 rescues F508del-CFTR function in native cystic fibrosis epithelial cells. Gene Ther 22, 908–916 (2015).

50. Wiklander, O. P. et al. Extracellular vesicle in vivo biodistribution is determined by cell source, route of administration and targeting. J Extracell Vesicles 4, 26316 (2015).

51. Mentkowski, K. I. & Lang, J. K. Exosomes Engineered to Express a Cardiomyocyte Binding Peptide Demonstrate Improved Cardiac Retention in Vivo. Sci Rep 9, 10041 (2019).

52. Bozic, C. R. et al. The murine interleukin 8 type B receptor homologue and its ligands. Expression and biological characterization. J Biol Chem 269, 29355–29358 (1994).

53. Saraiva, M. & O’Garra, A. The regulation of IL-10 production by immune cells. Nat. Rev. Immunol. 10, 170–181 (2010).

54. Domscheit, H., Hegeman, M. A., Carvalho, N. & Spieth, P. M. Molecular Dynamics of Lipopolysaccharide-Induced Lung Injury in Rodents. Front. Physiol. 11, 36 (2020).

55. Alvarez-Erviti, L. et al. Delivery of siRNA to the mouse brain by systemic injection of targeted exosomes. Nat. Biotechnol. 29, 341–345 (2011).

56. Kooijmans, S. et al. Electroporation-induced siRNA precipitation obscures the efficiency of siRNA loading into extracellular vesicles. Journal of Controlled Release 172, 229–238 (2013).

57. Yuan, F., Li, Y.-M. & Wang, Z. Preserving extracellular vesicles for biomedical applications: consideration of storage stability before and after isolation. Drug Deliv. 28, 1501–1509 (2021).

58. Yuan, J.-N. et al. MiR-302a Limits Vascular Inflammation by Suppressing Nuclear Factor-κ B Pathway in Endothelial Cells. Front. Cell Dev. Biol. 9, 682574 (2021).

59. Li, J. et al. Inhalable Stem Cell Exosomes Promote Heart Repair After Myocardial Infarction. Circulation 150, 710–723 (2024).

60. Devaney, J., et al. Human Mesenchymal Stromal Cell Derived Exosomes and Conditioned Medium Are Nebulisable by Aerogen Nebulizer and Retain Anti-Inflammatory Properties. (2016).

